# SRRM234-dependent alternative splicing links ATM function to tissue-specific E2F expression

**DOI:** 10.64898/2026.12.23.776550

**Authors:** Yining Li, Athulya Gopi, Noor Randhawa, Junghyun Lim, Nam-Sung Moon

## Abstract

Cytoplasmic DNA (cytoDNA) accumulation is a hallmark of cellular stress and can trigger innate immune responses. However, the mechanisms underlying its accumulation remain poorly understood. Here, we investigated whether defective DNA damage repair contributes to cytoDNA accumulation in Drosophila salivary glands (SGs) by examining the consequences of Ataxia-Telangiectasia Mutated (ATM) dysfunction. We found that ATM-mutant SGs accumulate cytoDNA, similar to SGs lacking an alternatively spliced isoform of the E2F transcription factor, *de2f1b*. Notably, although overall *de2f1* expression remained relatively unchanged, *de2f1b* expression was specifically deregulated in ATM-mutant SGs, suggesting that ATM dysfunction affects the alternative splicing of *de2f1*. We further discovered that the expression of the active form of SRRM234, a master regulator of microexon splicing, is deregulated in ATM-mutant SGs, and that it is required to produce the *de2f1b* isoform. These findings reveal an unexpected link between ATM-dependent DNA damage responses and tissue-specific expression of *de2f1b*, highlighting the role of E2F in maintaining genomic integrity during SG development.

## Introduction

The endocycle is a variant of the cell cycle in which cells replicate their genomic DNA without undergoing cytokinesis [1]. As a result, endocycling cells become polyploid, containing multiple copies of their genome. Polyploidy can arise through two forms of endocycle, endomitosis and endoreplication. During endomitosis, cells enter mitosis but fail to complete cell division, resulting in polyploid cells with multiple nuclei [2]. In contrast, cells undergoing endoreplication bypass mitosis completely and repeatedly alternate between the G and S phases of the cell cycle [3]. This produces cells with a single enlarged nucleus containing multiple copies of the genome.

Endoreplication is widely employed during Drosophila development. Many larval tissues, including the salivary glands (SG), fat body, gut, and trachea, undergo endoreplication to increase cell size and genome content [4]. In particular, Drosophila SG cells undergo up to ten consecutive rounds of endoreplication, reaching a final ploidy of 1024C [5]. However, endoreplicating cells in the SG do not fully replicate their genome during S phase, resulting in underrepresented regions (URs) [6] that are found in pericentric heterochromatin and late replicating euchromatic regions [7, 8]. High-throughput sequencing has identified more than 100 euchromatic URs in the SG genome [9]. Notably, due to incomplete replication, DNA repair pathways are naturally activated in the SG to prevent accumulation of free DNA ends [9]. Instead of synthesizing missing DNA sequences, local non-sequence specific DNA repair processes largely result in deletion and inversion at the URs. However, the regulatory mechanism by which stalled replication forks at URs activate repair pathways during endoreplication is largely unexplored.

The E2F family of transcription factors are key regulators of the cell cycle, including endoreplication [10]. In mammals, the atypical E2Fs, E2F7 and E2F8, promote endoreplication by repressing a group of genes involved in the G2-to-M phase transition [11]. In Drosophila, the role of dE2F1 in regulating Cyclin E (CycE) expression is critical for the oscillatory nature of endoreplication [12, 13]. During the G1-to-S phase transition, accumulation of dE2F1 proteins induces *CycE* expression, thereby promoting S-phase entry. During the S phase, elevated CycE-Cdk2 activity triggers dE2F1 degradation through an E3 ubiquitin ligase complex, CRL4^Cdt2^, which targets a PIP motif in dE2F1. Consequently, dE2F1 activity is reduced, dampening *CycE* expression toward the end of S phase. When CycE-Cdk2 activity is sufficiently attenuated, dE2F1 accumulates again and promotes *CycE* expression to initiate the next cycle of endoreplication. This feedback mechanism between dE2F1 and CycE is essential for the oscillatory nature of endoreplication and proper SG development [13]. The vital function of dE2F1 in endoreplication of the Drosophila SG is further illustrated by the discovery that an alternatively spliced isoform of *de2f1*, *de2f1b*, is necessary for SG development [14]. The only difference between the canonical *de2f1* isoform, *de2f1a*, and *de2f1b* is the inclusion of a 48-nucleotide microexon in *de2f1b*. The loss of *de2f1b* results in defects in endoreplication, characterized by highly variable nuclear size due to deregulated expression of *dacapo*, a negative regulator of the CycE-Cdk2 activity [15].

More recently, we have discovered that *de2f1b* deficiency in the SG has cellular consequences beyond endoreplication defects [16]. Analysis of *de2f1b* SGs revealed an increased level of DNA repair activity measured by a phospho-specific antibody against H2Av (γH2Av), the Drosophila equivalent of γH2AX. Moreover, cells in *de2f1b* SGs failed to properly repair DNA as their nuclei became TUNEL positive. One of the surprising observations from this study was that detectable levels of DNA are present in the cytoplasm of *de2f1b* SGs. This observation raised the possibility that DNA repair defects during SG development may lead to accumulation of cytoplasmic DNA (cytoDNA).

Ataxia-Telangiectasia Mutated (ATM) is a phosphatidylinositol 3-kinase (PI3K)-related kinase that was originally identified as the gene responsible for ataxia-telangiectasia (A-T) [17]. Cells derived from A-T patients display defects in activation of DNA damage-induced cell-cycle checkpoints [18, 19]. ATM is primarily activated in response to DNA double-strand breaks and is required for an appropriate cellular response to DNA damage, including cell-cycle arrest, activation of DNA repair, and induction of cell death. ATM phosphorylates numerous downstream targets, including Chk2, p53, and H2AX [19]. Importantly, studies in mice have shown that ATM deficiency leads to the accumulation of cytoplasmic DNA and the activation of innate immune responses in microglia [20]. The authors of the study proposed that chronic activation of innate immune responses in microglia contributes to cerebellar ataxia in A-T patients.

In this study, we investigated whether a defective DNA repair system can contribute to cytoDNA accumulation in Drosophila SGs by examining ATM mutant flies. We found that ATM mutant SGs, like *de2f1b* SGs, accumulate cytoDNA. Further examination revealed that *de2f1b* expression is specifically deregulated in ATM mutant SGs while overall *de2f1* levels are relatively unchanged. We also found that the expression of the active form of SRRM234, a master regulator of microexon splicing, is deregulated in ATM mutant SGs, and that it is required for the splicing of the *de2f1b* isoform. Our findings uncovered a novel regulatory network linking DNA damage and microexon splicing, which contributes to the tissue-specific expression of *de2f1b* during development.

## Results

### Cytoplasmic DNA accumulation correlates with the severity of DNA repair defects in ATM mutant salivary glands

To determine whether ATM deficiency results in cytoDNA accumulation in the *Drosophila* SG, we analyzed three *Drosophila* ATM mutant alleles: *tefu^3^*, *tefu^6^*, and *tefu^8^* [21, 22]. Both the *tefu^3^* and *tefu^6^* alleles contain premature stop codons and are predicted to produce truncated ATM proteins lacking the PI3Kc kinase domain (Fig 1A). In contrast, *tefu^8^* is a temperature-sensitive allele carrying a missense mutation (L2429F) in the FRAP-ATM-TRRAP C-terminal (FATC) domain, which is critical for the kinase activity (Fig 1A). Although *tefu^3^* and *tefu^6^* alleles were previously reported to be lethal only at the pupal stage [21], we did not recover any homozygous mutants at the larval stage from the *tefu^3^* and *tefu^6^* stocks obtained from the Bloomington Drosophila Stock Center. This discrepancy is likely due to the acquisition of additional lethal mutations in these stocks, as *tefu^3/6^* trans-heterozygous larvae were readily obtained. An antibody against dsDNA (Anti-dsDNA) revealed that SGs from both *tefu^3/6^* trans-heterozygotes and *tefu^8^* homozygotes raised at the non-permissive temperature (25°C) accumulated cytoDNA (arrows in Fig 1B). Interestingly, *tefu^8^* SGs contained substantially more cytoDNA-positive cells than *tefu^3/6^* SGs (Fig 1B). Importantly, the number of cytoDNA-positive cells in *tefu^8^* SGs decreased dramatically when larvae were reared at the permissive temperature (18°C), indicating that cytoDNA accumulation is dependent on the *tefu^8^* mutation.

**Fig 1.**
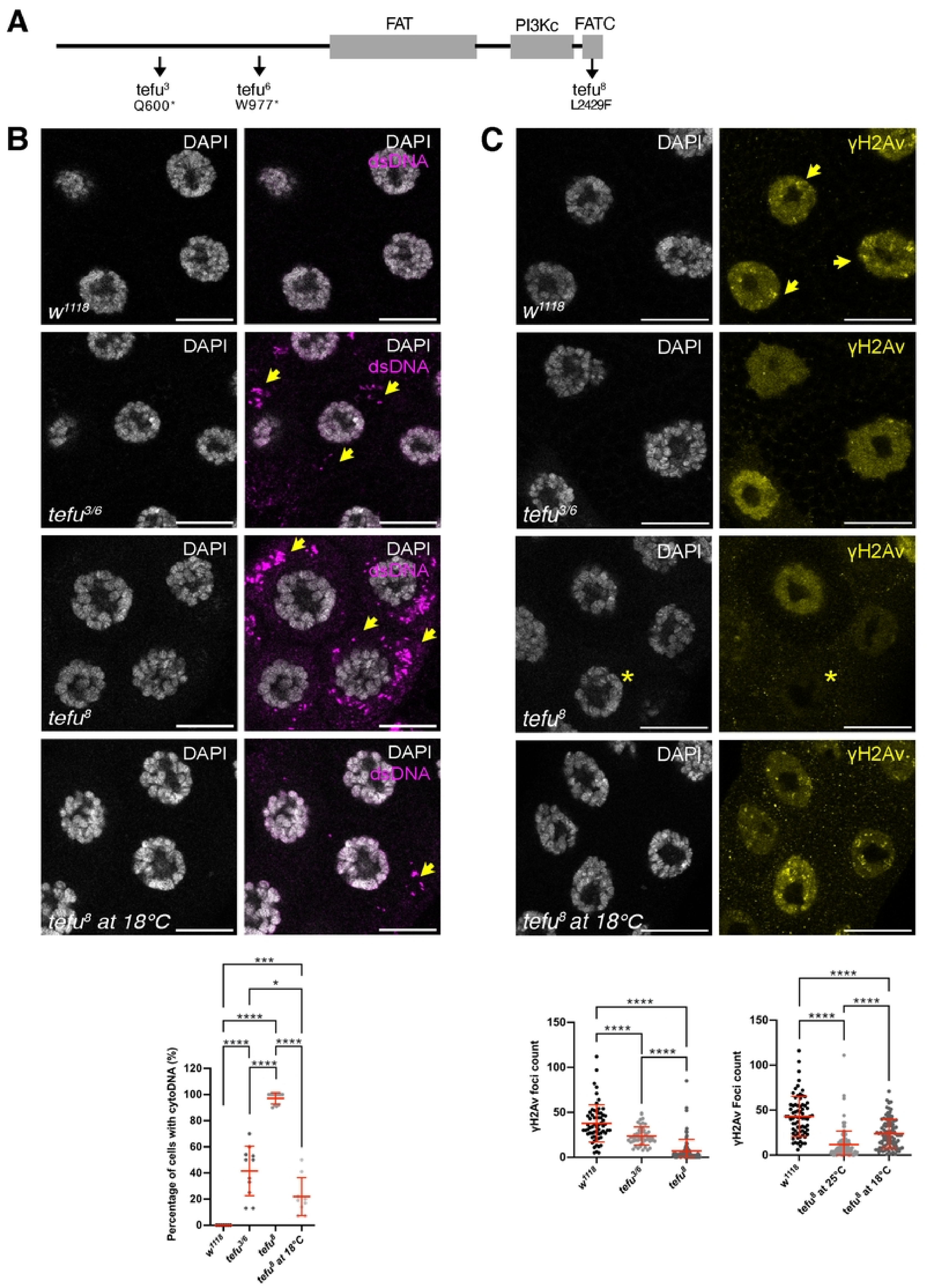
Cytoplasmic DNA accumulation correlates with reduced DNA repair activity in ATM mutant salivary glands. (A) The schematic describes the ATM mutations associated with three *tefu* alleles used in this study. (B) Control (*w^1118^*) and ATM mutant (*tefu^3/6^* and *tefu^8^*) SGs are fluorescently labelled with an antibody against double-stranded DNA (dsDNA; magenta) and DAPI (white) (scale bars: 25 μm). Yellow arrows mark the cytoplasmic DNA (cytoDNA). *tefu^8^* SGs from larvae raised at 18°C are also shown (*tefu^8^* at 18°C). Quantification of cells with cytoDNA is also shown (*p<0.05, ***p<0.001, ****: p<0.0001). (C) Control and ATM mutant SGs are fluorescently labelled with an antibody against γH2Av (yellow) and DAPI (white) (scale bars: 25 μm). γH2Av foci are marked with yellow arrows. In *tefu^8^*SGs, nuclei in which the γH2Av signals are indistinguishable from the background signals from the cytoplasm are marked by yellow asterisks The number of γH2Av foci per nucleus is quantified and shown in the lower panel. (****: p<0.0001).

Despite *tefu^8^* alleles expressing a full-length protein while *tefu^3/6^* alleles express ATM lacking the kinase domain, *tefu^8^* SGs displayed a more severe cytoDNA phenotype than *tefu^3/6^* SG (Fig 1B). This prompted us to examine the DNA repair activity in *tefu* SGs. During SG endoreplication, late-replicating regions of the genome are under-replicated and require continuous DNA repair [9], which can be visualized by an anti-γH2Av (arrows in Fig 1C). As expected, all ATM mutant SGs exhibited substantially fewer γH2Av foci than control SGs.

Importantly, this reduction was more pronounced in *tefu^8^* SGs than in *tefu^3/6^* SGs (Fig 1C). Notably, we occasionally observed *tefu^8^* SG cells in which nuclear γH2Av signals were virtually indistinguishable from the background cytoplasmic signals (asterisks in Fig 1C). Such nuclei were not observed in either *tefu^3/6^* or *tefu^8^* SGs raised at the permissive temperature. This result suggests that the *tefu^8^* allele may produce effects beyond a simple loss of ATM kinase activity (see Discussion). Nevertheless, our data revealed a correlation between the severity of DNA repair defects and cytoDNA accumulation in ATM-deficient SGs.

### *de2f1b* expression is reduced in ATM mutant SGs

In mammals, E2F1 has been shown to be a direct substrate of ATM [23]. However, the ATM phosphorylation site is not conserved in the Drosophila counterpart, dE2F1, and the ATM-dependent mechanism regulating dE2F1 activity has not been established. Nevertheless, because cytoDNA accumulation is associated with loss of the alternatively spliced *de2f1* isoform, *de2f1b* [16], we asked whether *de2f1b* expression is altered in *tefu* SGs. Expression levels of total *de2f1* and *de2f1b* isoforms were measured separately by RT-qPCR using primers targeting exons common to both isoforms, and *de2f1b*-specific exons respectively (Fig 2A). Strikingly, *de2f1b* expression was drastically reduced in ATM mutant SGs while total *de2f1* expression remained largely unchanged. Consistent with the reduced expression of *de2f1b*, the expression of many E2F-regulated genes was also significantly decreased in *tefu^8^* SGs (Fig 2B), a phenotype previously observed in *de2f1b* SGs [15]. This result indicates that *de2f1b* expression in the SG is regulated by ATM and that *de2f1b* deregulation likely contributes to cytoDNA accumulation observed in *tefu* SGs.

**Fig 2.**
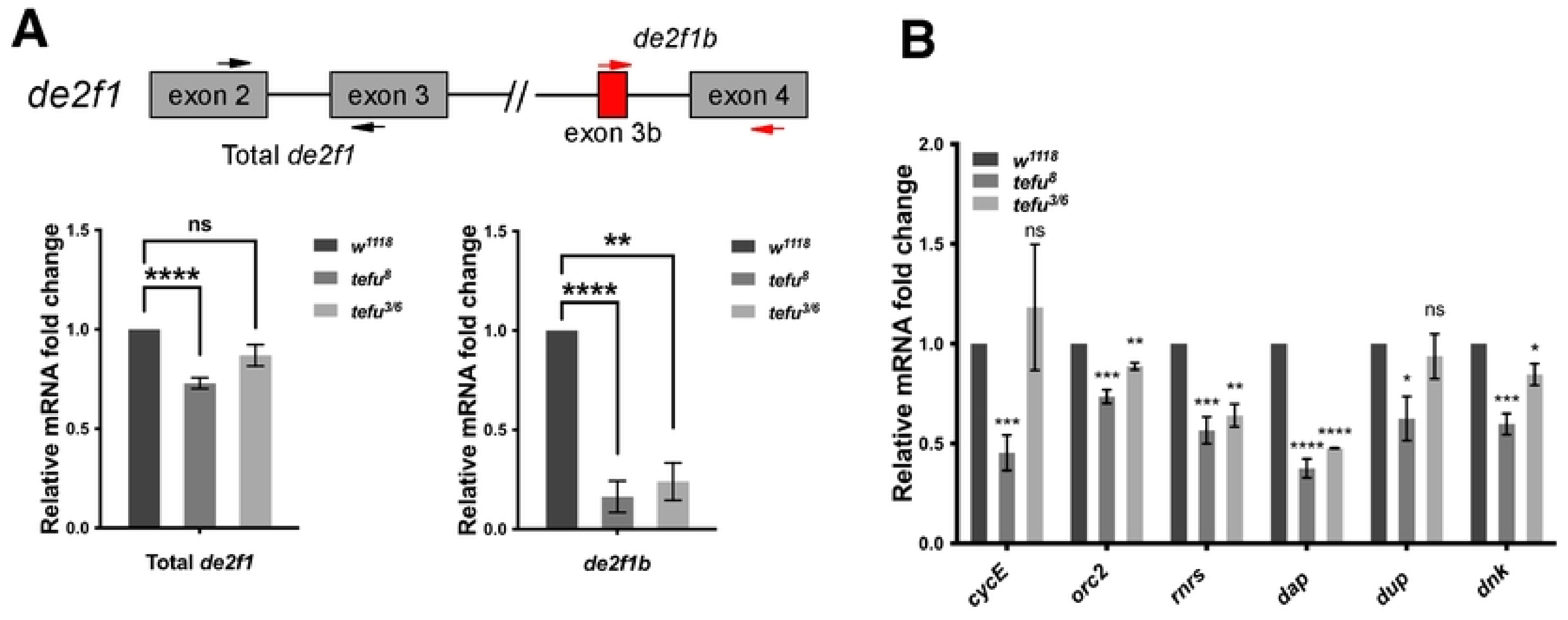
*de2f1b* expression is deregulated in ATM mutant SGs. (A) The schematic illustrates the primer pairs used to determine total *de2f1* transcript levels (black arrows) and the level of the alternatively spliced form of *de2f1*, *de2f1b* (red arrows). The relative expression levels of total *de2f1* and *de2f1b* in *tefu^8^* and *tefu^3/6^* SGs are determined by RT-qPCR (****: p<0.0001, **: p<0.01). (B) The relative expression levels of E2F1-regulated genes in *tefu^8^* and *tefu^3/6^* SGs are determined by RT-qPCR (****: p<0.0001, ***: p<0.001, **: p<0.01, *: p<0.05). A minimum of three independent experiments were used to determine the relative expression levels.

### ATM regulates alternative usage of transcription termination of srrm234

The severe reduction in the *de2f1b* levels with marginal changes in overall *de2f1* levels (Fig 2A) indicates that the expression of *de2f1b* in the SGs may be regulated at the level of microexon splicing. SRRM234 is the *Drosophila* ortholog of the Serine/Arginine Repetitive Matrix (SRRM) that plays a crucial role in microexon splicing in neurons [24]. Interestingly, the *srrm234* gene has alternative polyadenylation (pA) sites where the distal site allows the inclusion of the exon encoding the enhancer of microexons (eMIC) domain required for SRRM234 activity. Previous studies demonstrated that alternative pA usage is developmentally regulated, and that the active form of SRRM234 containing an intact eMIC domain is specifically expressed in neuronal tissues [25]. The same study also showed the evidence that the active SRRM234 isoform is expressed in the SG. Importantly, studies in mammals have shown that alternative pA site usage represents a major class of DNA damage-induced RNA processing events [26]. This led us to investigate whether the alternative pA site usage of *srrm234* is affected in *tefu* SGs. We used two independent approaches. First, RT-qPCR primers were designed to amplify transcripts containing the exons encoding the eMIC domain (red arrows in Fig 3A). They were used to specifically measure the level of the active form of *srrm234*. A second set of primers was designed to amplify exons common to all *srrm234* isoforms to measure the total *srrm234* level (black arrows in Fig 3A). Although the total *srrm234* level was reduced by approximately 20% in ATM mutant SGs, transcripts containing intact eMIC were reduced by more than 50% (Fig 3B). We next used HCR RNA-FISH [27] to independently examine *srrm234* expression in SGs. Two probes were designed: one targeting two exons common to all *srrm234* transcripts (black bar in Fig 3A) and a second targeting the two exons encoding the eMIC domain (red bar in Fig 3A). As a control, we used the *srrm234ΔC* allele, in which the last exon encoding the C-terminal half of the eMIC domain was deleted using CRISPR [25]. Quantification of nuclear HCR-FISH signals using the probe targeting the common exons revealed that the overall *srrm234* expression level was similar despite being slightly increased in both *srrm234ΔC* and *tefu^8^* SGs (Fig 3C). In contrast, the probe specifically targeting the two eMIC-encoding exons revealed a significant reduction in *tefu^8^* SGs (Fig 3D). Together, these results indicate that ATM regulates the alternative pA usage of *srrm234* and promotes the expression of the active form of SRRM234 in the SG.

**Fig 3.**
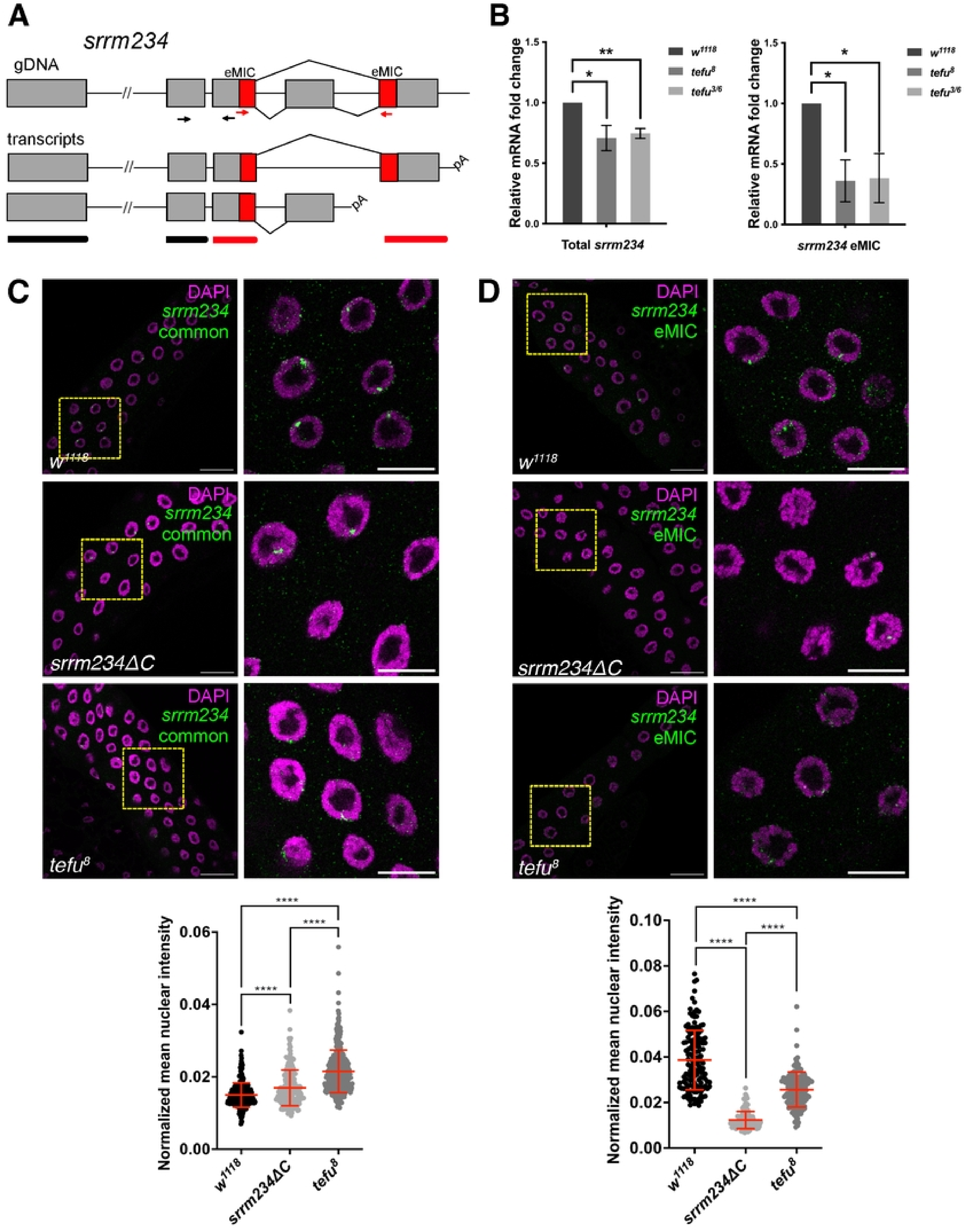
The *srrm234* expression is altered in ATM mutant SGs. (A) The schematic illustrates the genomic locus of *srrm234* (gDNA) and two transcripts with alternative polyadenylation sites. The eMIC domain (red), which is required for efficient microexon splicing, is encoded in the last two exons of *srrm234*. The primer pairs used to determine the expression levels of *srrm2/3/4* are shown as arrows. The lines at the bottom describe the coverage of the HCR-FISH probe used in this figure. Black primers and probes target common exons of *srrm234* while red ones specifically target the exons encoding eMIC. (B) The relative expression levels of total *srrm234* and the *srrm234* transcripts with the functional eMIC domain are determined by RT-qPCR (**: p<0.01, *: p<0.05). The averages of four independent experiments are shown. (C and D) HCR-FISH was performed to visualize the expression of *srrm234* transcripts. Probes targeting the common exons (C) and the last two exons (D) are shown (scale bars: 50 μm). The right panels show magnified views of the boxed areas (scale bars: 25 μm). The bottom panels show the quantification of the nuclear FISH intensity normalized by DAPI (****: p<0.0001).

### Microexon splicing of *de2f1* is regulated by SRRM234

To investigate whether SRRM234 regulates *de2f1* microexon splicing, we first asked if *de2f1b* expression is altered in *srrm234ΔC* mutants. As shown in Fig 4A, although total *de2f1* expression was not significantly changed in *srrm234ΔC* SGs, *de2f1b* expression was strongly reduced, similar to what was observed in ATM mutant SGs (Fig 2A). Interestingly, this effect was tissue-specific, as *de2f1b* expression was increased in *srrm234ΔC* wing discs (Fig 4B). This result also indicates that an SRRM234-independent mechanism exists to promote *de2f1b* splicing in other tissues. To verify the notion that SRRM234 regulates *de2f1* microexon splicing, we designed a GFP-based splicing sensor that specifically monitors *de2f1b* splicing (Fig 4C). We cloned a genomic fragment spanning the 3′ end of exon 3 to the 5′ end of exon 4 into a GFP expression vector (see materials and methods). A single nucleotide was then inserted into the middle of the microexon, and a single nucleotide was removed between exon 4 and the GFP coding sequence (Fig 4C). Consequently, skipping of the microexon places GFP out of frame, whereas inclusion of the microexon keeps the GFP reading frame intact. This allows the sensor construct to specifically monitor the splicing events that include the *de2f1b*-specific microexon. Importantly, no stop codon was introduced by the frame shift caused by the nucleotide insertion. Unexpectedly, the expression of the splicing sensors in the SG driven by *fkh-Gal4* produced very weak GFP signals, requiring an anti-GFP antibody to visualize the sensor expression. This could indicate that the sensor construct lacks an important regulatory element for efficient microexcon splicing and/or that the frame shift in exon 4 caused by the single nucleotide insertion in 3b microexon destabilize protein. Nevertheless, visualizing the sensor expression with an anti-GFP antibody revealed that the sensor is expressed both in the nucleus and the cytoplasm of the SG and that its expression is strongly reduced in *srrm234ΔC* SGs (Fig 4C). Taken together, these results indicate that microexon splicing of de2f1 is regulated by SRRM234.

**Fig 4.**
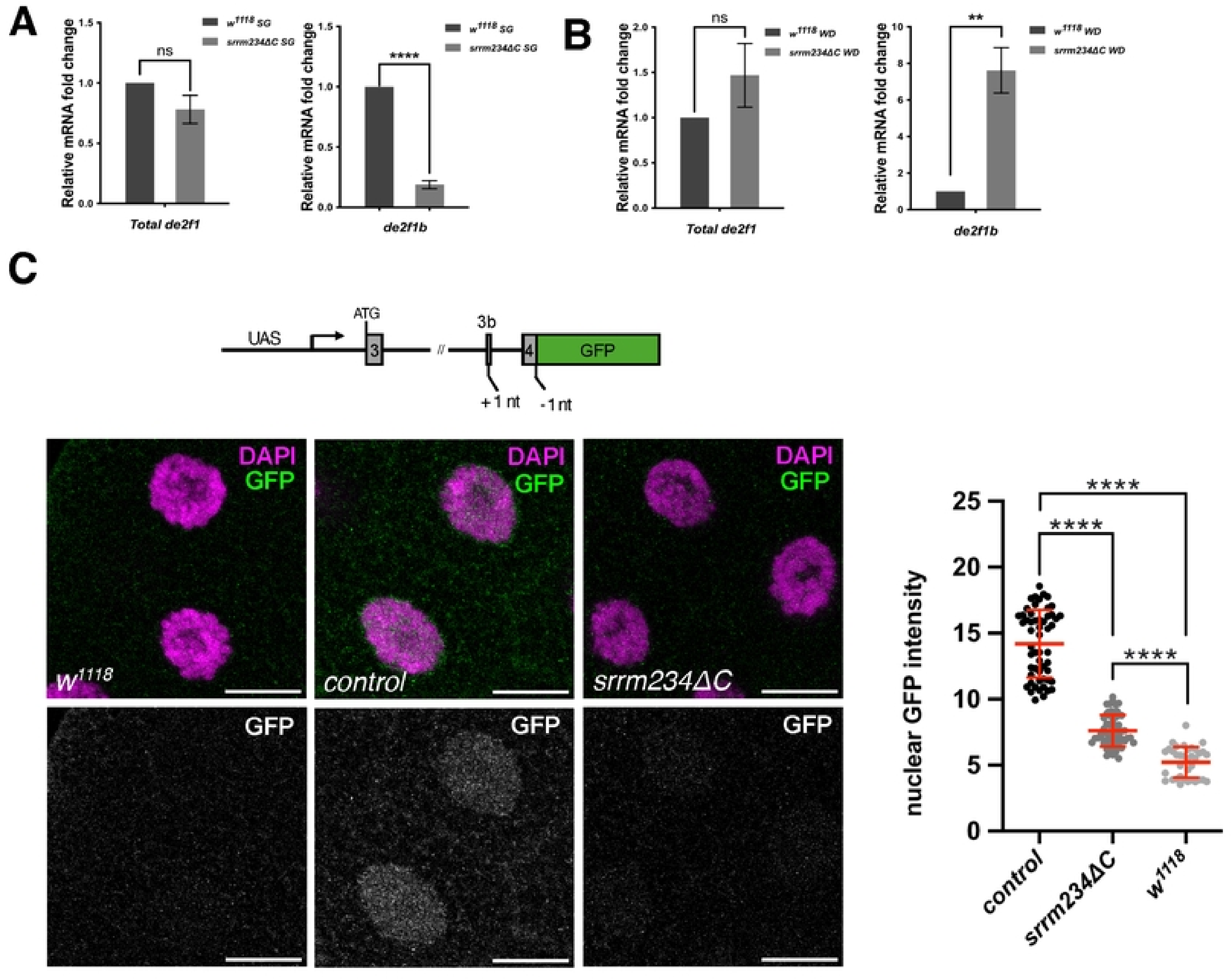
Microexon splicing of *de2f1b* is regulated by SRRM234. (A and B) The relative expression levels of the total *de2f1* and the *de2f1b* isoform in control (*w^1118^*) and *srrm234ΔC* SGs (A) and wing discs (B) are determined by RT-qPCR using the primers described in Figure 2A (**: p<0.01, ****: p<0.0001). (C) The schematic illustrates a GFP sensor construct that specifically detects *de2f1b* splicing. The GFP sensors are expressed in control, *srrm234ΔC,* and *w^1118^* SGs, and their signal intensities from nuclei are quantified (****: p<0.0001).

### *Srrm234ΔC* SGs accumulate cytoDNA in an E2F-dependent manner

To determine the functional significance of the reduced *de2f1b* expression in *srrm234ΔC* SGs, we investigated whether *srrm234ΔC* SGs also contain cytoDNA. The anti-dsDNA revealed that *srrm234ΔC* SGs indeed accumulate cytoDNA (Fig 5A). Because overexpression of *de2f1,* either *de2f1a* or *de2f1b,* has been shown to induce apoptosis and has a strong effect on *cycE* expression affecting endoreplication [14], we were unable to test if *de2f1b* overexpression suppresses the cytoDNA accumulation in *srrm234ΔC* SGs. Instead, we took advantage of the antagonism between *de2f1* and *de2f2.* dE2F1 is a potent activator of transcription while dE2F2 is a repressor [28]. Because they regulate many common target genes, the phenotypes observed in *de2f1* mutant flies can be suppressed by *de2f2* mutations. For example, *de2f2* mutations are shown to suppress the early larval lethality of *de2f1* mutants, allowing *de2f2; de2f1* double mutant flies to develop to the pupal stage [28]. Similarly, we observed that *de2f2*; *de2f1b* SGs have a lower level of cytoDNA compared to *de2f1b* SGs (Fig 5B), indicating that *de2f2* mutations suppress cytoDNA accumulation caused by *de2f1b* deficiency. Importantly, *de2f2* SGs do not have a detectable level of cytoDNA (S1 Fig). We next asked whether *de2f2* mutations can also suppress the cytoDNA accumulation observed in *srrm234ΔC* SGs. As shown in Fig 5C, *de2f2; srrm234ΔC* SGs have a significantly lower level of cytoDNA compared to *srrm234ΔC* SGs. This result indicates that cytoDNA accumulation observed in *srrm234ΔC* SGs is E2F-dependent, likely caused by decreased expression of the *de2f1b* isoform.

**Fig 5.**
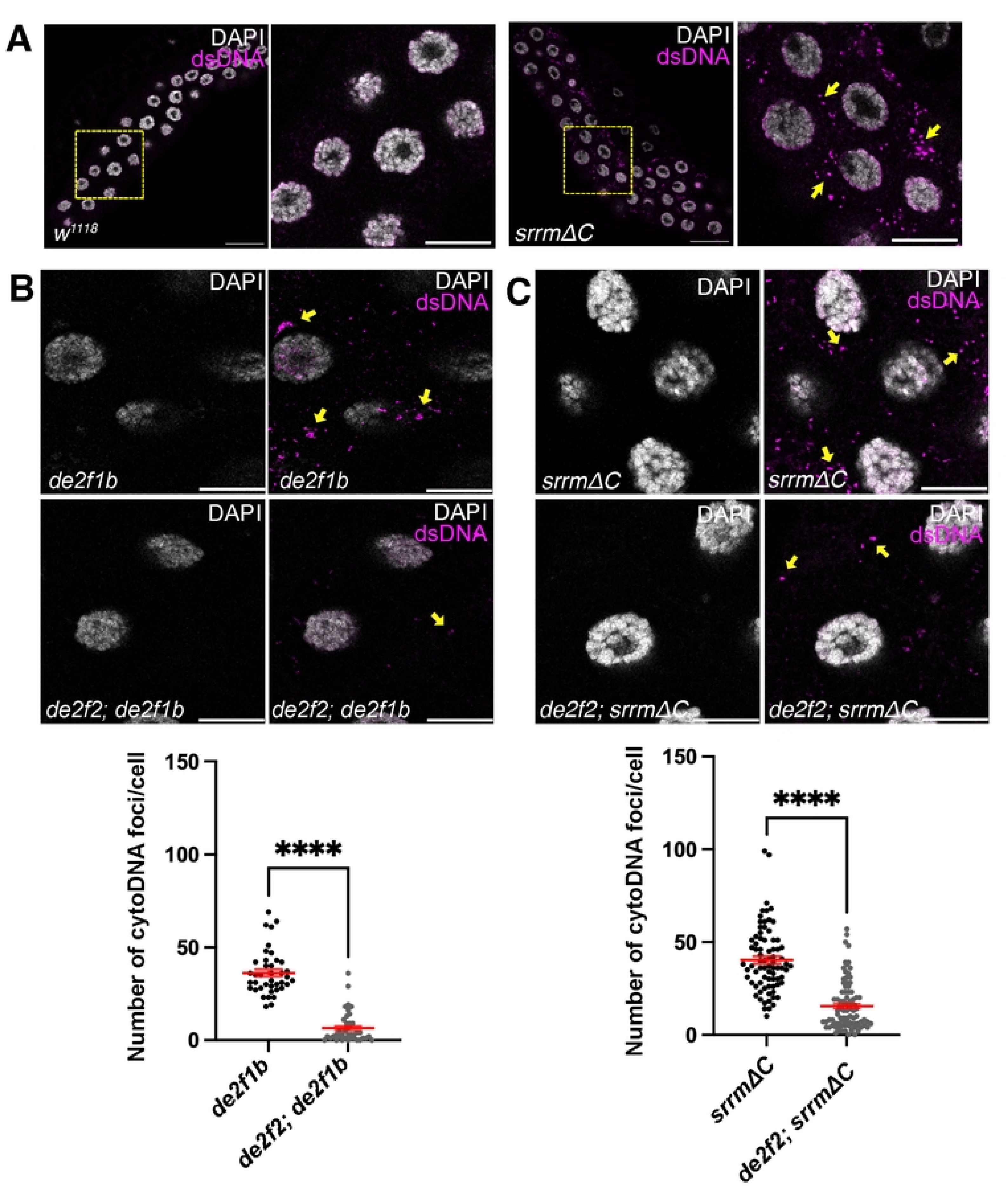
*Srrm234ΔC* SGs accumulate cytoDNA in an E2F-dependent manner. (A) Control (*w^1118^*) and *srrm234ΔC* SGs are fluorescently labelled with an antibody against double-stranded DNA (dsDNA; magenta) and DAPI (white). A magnified view of the indicated area (yellow boxes) is also shown (scale bars: 50 μm & 25 μm for the magnified view). (B) *de2f1b* and *de2f2; de2f1b* SGs, and (C) *srrm234ΔC* and *de2f2; srrm234ΔC* SGs are fluorescently labelled with an antibody against double-stranded DNA and DAPI. The graphs show the number of cytoDNA foci per cell of the indicated genotypes (****: p<0.0001, scale bars: 25 μm). The yellow arrows mark the cytoDNA.

## Discussion

This study originated from our investigation of the role of DNA repair in cytoDNA accumulation using ATM-deficient SGs. Unexpectedly, genetic analysis revealed a regulatory network linking ATM, SRRM234, and dE2F1. Specifically, we found that in the SG, where DNA damage naturally occurs during development, ATM regulates the alternative splicing of a *de2f1* microexon through SRRM234, a master regulator of microexon splicing. These findings explain the SG-specific enrichment of *de2f1b* expression and uncover a regulatory link between DNA damage, alternative splicing, and E2F regulation in Drosophila.

Although cytoDNA was observed in both *tefu^3/6^* and *tefu^8^* SGs, the severity of the phenotype correlated with the extent of the DNA repair defect (Fig 1B and 1C). Given that both the *tefu^3^* and *tefu^6^* alleles encode truncated ATM proteins lacking the kinase domain, it was unexpected that *tefu^8^* SGs, which presumably express full-length ATM, displayed a more severe phenotype. One possible explanation is that the missense mutation in the *tefu^8^* allele, which affects the FATC domain, results in a gain-of-function protein. In mammals, the FATC domain has been shown to mediate the interaction between ATM and Tip60, a histone acetyltransferase required for ATM kinase activity [29]. Interestingly, Tip60 also interacts with other members of the PIKK family, including ATR and DNA-PK, through their FATC domains. Therefore, the leucine-to-phenylalanine substitution in *tefu^8^* may alters ATM–Tip60 interactions and potentially interferes more broadly with Tip60-dependent functions, thereby affecting the activity of multiple kinases involved in the DNA damage response.

Although mammalian ATM directly phosphorylates E2F1 during the DNA damage response [23], a functional link between ATM and *Drosophila* E2F1 has not previously been established. Similarly, while dE2F1 is required for context-dependent DNA damage-induced cell death, the crosstalk between p53 and E2F family proteins does not exist in Drosophila [30, 31]. Here, we show that *de2f1b* expression is regulated by ATM (Fig 2A), suggesting that, despite differences in the underlying molecular mechanisms, the functional interplay between ATM and E2F may be evolutionarily conserved. In mammals, ATM-dependent phosphorylation stabilizes E2F1, sustaining its activity to promote apoptosis in response to DNA damage [23]. In Drosophila, a similar outcome is likely achieved. We previously showed that dE2F1b is a stronger transcriptional activator than dE2F1a [14], indicating that ATM-dependent regulation of *de2f1b* expression may have an effect analogous to ATM-mediated stabilization of E2F1.

However, the functional significance of ATM-dependent *de2f1b* expression in the SG remains unclear. It is unlikely that dE2F1b promotes apoptosis in this tissue, as polyploid cells, including SG cells, are naturally resistant to cell death [32]. We previous showed that *de2f1b* SGs exhibit elevated levels of γH2Av, raising the possibility that dE2F1b contributes to efficient DNA repair downstream of ATM [16]. Consistent with this idea, dE2F1 regulates the expression of numerous genes involved in DNA repair [33]. Taken together, our observation suggests that ATM-dependent regulation of *de2f1b* splicing enhances dE2F1 activity to support DNA repair in endoreplicating tissues.

SRRM234 is primarily known for its role in promoting microexon splicing in the nervous system [24]. Consistent with this function, *srrm234ΔC* flies exhibit a range of neurological and behavioral abnormalities [25]. The same study also showed that these flies are smaller and exhibit a 20% reduction in body weight after hatching, which was attributed to impaired expression of neuronal insulin-like peptides. Our finding that SRRM234 is required for *de2f1b* splicing in the SG suggests that its function may extend beyond neurodevelopmental processes. Furthermore, given that ATM regulates the expression of the functional *srrm234* isoform,

SRRM234 may represent an important downstream regulator of the DNA damage response. Interestingly, non-neuronal tissues such as the ovary and testis do express *srrm234* transcripts that lack the last exon encoding the C-terminal half of the eMIC domain (Fig 4A and [25]). This raises the possibility that the functionally active form of SRRM234 is induced in response to DNA damage in these tissues. If this is the case, SRRM234 may have a broader role in coordinating tissue-specific responses to DNA damage. Identifying SRRM234-regulated genes and microexons in non-neuronal tissues, including the SG, will therefore provide important insights into previously unrecognized functions of SRRM234.

## Materials and methods

### Fly strains and maintenance

*Drosophila* stocks were maintained on standard fly food medium. Stocks and crosses were kept at 25°C unless otherwise specified. The following fly strains were obtained from the Bloomington *Drosophila* Stock Center: *Fkh-Gal4* (BDSC #78061), *tefu^3^* (BDSC #8625), *tefu^6^* (BDSC #8626), *tefu^8^* (BDSC #8624), *Df(3R)Exel6186* (BDSC #7665) and *Df(2L)BSC312* (BDSC #24338). The *srrm234-ΔC* flies were generously gifted to us by Dr. Lucia Prieto-Godino (Francis Crick Institute, London, UK), and *de2f2^c03344^* flies [34] were gifted to us by Dr. Maxim Frolov (University of Illinois at Chicago, Chicago, USA). The genotypes of the flies are listed in S Table 1.

### Immunostaining

Salivary glands (SGs) from wandering third instar larvae were dissected in 1X PBS and immediately fixed in 4% formaldehyde for 30 minutes at room temperature. Fixed tissues were washed twice in 0.3% PBST (0.3% Triton X-100 in 1X PBS), each wash for 10 minutes. After washing, tissues were briefly kept in 0.1% PBST (0.1% Triton X-100 in 1X PBS) and then incubated with primary antibody (1/100) in 0.1% PBST and 5% NGS (normal goat serum) at 4°C overnight. The next day, tissues were washed five times, each time for 10 minutes, in 0.1% PBST, and then incubated in the appropriate secondary antibody (1/200) in 0.1% PBST and 5% NGS at room temperature for 2 hours. Finally, after washing with 0.1% PBST, tissues were stained with DAPI (1/100) to visualize DNA, then mounted on glass slides using a glycerol-based mounting medium (90% glycerol in PBS and n-propyl 3,4,5 trihydroxybenzoate). The primary antibodies are listed in S Table 2.

### Microscopy and image processing

The fluorescently labeled samples were imaged using a Leica SP8 point-scanning confocal microscope with either a 40X/1.3 oil-immersion objective or a 63X/1.4 oil-immersion objective at the Advanced BioImaging Faculty of McGill University. The acquired z-stack images were processed in Fiji to produce the representative images shown in the figures.

### *de2f1b* splicing sensor

The sensor construct includes *de2f1* genomic sequences spanning from the 3′ end of exon 3 (3R: 21624039) to the 5′ end of exon 4 (3R: 21625260) followed by the GFP coding sequence. During the synthesis of the sequences, a single nucleotide, C, was inserted in the *de2f1b* microexon at the nucleotide position 26 of the exon, and one nucleotide was removed from the junction between exon 4 and the GFP sequence. This construct was designed in a manner that the GFP sequence is in frame only when the microxon with the single nucleotide is included during splicing (Figure 4C). The synthesized DNA was subcloned into the pUASTattB vector and inserted at the attP40 site on the 2^nd^ chromosome.

### Gene expression analysis

To perform RT-qPCR, RNA was extracted from third-instar larval salivary glands using the RNeasy Mini Kit (Qiagen #74104). 300ng of RNA was used to synthesize cDNA using the iScriptTM cDNA Synthesis Kit (Bio-Rad #1708891). qPCR was performed to analyze gene expression by mixing cDNA with appropriate primers and a reaction mixture from the DyNamo Flash SYBR Green qPCR Kit (Thermo Scientific #F415). The results were normalized to the housekeeping gene *rp49*. qPCR results of mutant samples were normalized to the control, and a two-tailed unpaired t-test was performed on the results, with p<0.05 considered statistically significant. The error bars indicate the standard deviation. Primers used in this paper are listed in Table S3.

### HCR RNA-FISH

HCR RNA-FISH was performed with the HCR™ Gold RNA-FISH kit from Molecular Instruments. Salivary glands from wandering third instar larvae were dissected in 1X PBS and immediately fixed in 4% formaldehyde for 20 minutes at room temperature. Fixed tissues were washed three times for five minutes with 1X PBS with 0.1% Tween 20 (PBST). Following washing, tissues were rehydrated sequentially in 100%, 75%, 50%, 25% methanol in PBST. After rehydration, tissues were rinsed three times in PBST and incubated in 10 μg/ml proteinase K for 5 minutes. After three times of washing with PBST, tissues are fixed again in 4% formaldehyde for 20 minutes at room temperature. Following sample preparation, the probe hybridization and amplification steps were performed according to the HCR RNA-FISH protocol with the following modifications. During the probe hybridization step, 250 μL of probe hybridization buffer and 1 pmol of probe were used per sample. During the amplification step, 250 μL of amplification buffer and 2.5 μL of hairpins 1 and 2 were used per sample. Finally, during the first 30 min wash with 500 µL of 5× SSCT, tissues were stained with DAPI (1/100) to visualize DNA. Samples were then mounted on glass slides using a glycerol-based mounting medium (90% glycerol in PBS and n-propyl 3,4,5 trihydroxybenzoate). Probe sets targeting the common exons and the last two exons of *srrm234* were both used with the X2 Alexa Fluor 546 amplifier from Molecular Instruments.

### Quantification of the number of cells with cytoDNA

Cells that contain cytoplasmic DNA visible by DAPI staining were identified as cells with cytoDNA. The number of cells with cytoDNA was counted for each salivary gland, and a percentage relative to the total number of cells in the same salivary gland was calculated and plotted. Two-tailed unpaired t-tests were performed for statistical analysis of paired genotypes, either between control and the experiment or between two experimental genotypes.

### Quantification of nuclear H2Av foci

To distinguish nuclear foci from random background noise, the Difference of Gaussian algorithm was applied to the images using a Gaussian blur filter. Duplicate images at different blur strengths were subtracted (image1(σ=1) - image2(σ=2)) to remove high-frequency spatial information, including the background noise. Thresholding was then applied to preserve only the high-intensity foci signals. The number of foci was counted for each nucleus in focus using the Analyze Particles function. Two-tailed unpaired t-tests were performed for statistical analysis of the paired genotypes.

### Quantification of the nuclear fluorescent signal intensity

The nuclear fluorescent signal intensities of HCR RNA FISH, and *de2f1b* splicing GFP sensor were obtained by measuring the mean signal intensities of nuclei in focus using Fiji. The fluorescent signal intensity was then normalized to the mean DAPI intensity of the same nucleus. A two-tailed Mann-Whitney test was performed.

### Quantification of the cytoDNA foci

The number of cytoDNA foci was quantified from the anti0dsDNA signal for each cell using a Z-stack comprising 10 slices, with approximately five slices above and five slices below the plane corresponding to the maximum cross-sectional area of the nucleus. To distinguish true cytoDNA foci from the background noise, duplicate images processed with different levels of Gaussian blur were subtracted from one another in Fiji. Further background noise reduction was done by applying a fixed threshold parameter, which was kept consistent throughout every sample. The cellular boundaries were selected using the phalloidin signal, and the high-intensity signals corresponding to the cytoDNA foci following thresholding were quantified using the Analyze Particles function in Fiji. Two-tailed unpaired t-tests were performed for statistical analysis of the paired genotypes.

## Acknowledgements

We are grateful to Dr. Lucia Prieto-Godino (Francis Crick Institute, London, UK) and Dr. Maxim Frolov (University of Illinois at Chicago, Chicago, USA) for sharing *srrm234-ΔC* and *de2f2^c03344^* flies respectively. We would also like to thank the Bloomington Stock Center, Drosophila Genetic Resource Center (NIH P40OD018537). We also thank CIAN/ABIF for their assistance in confocal image acquisition.

## Supporting information

**S Fig 1**. ***de2f2* SGs do not accumulate cytoDNA.** *w^1118^*, *de2f1b* and *de2f2* SGs are fluorescently labelled with an antibody against double-stranded DNA (dsDNA; magenta) and DAPI. (scale bars: 25 μm).

**S Table 1. The genotypes of the flies.**

**S Table 2. The list of primary antibodies**

**S Table 3. Primer sequences**

**S1 File 1. Individual data points used to make all the graphs**

